# Coordinated expression of neighbouring genes is favoured over enhancer retargeting during B-cell differentiation

**DOI:** 10.64898/2026.12.16.774602

**Authors:** Rabia Gül Aydin, Johanna Denkena, Houyem Toukabri, Artur Soldevila, Leone Albinati, Renée Beekman

**Affiliations:** Department of Genome Biology, Centre for Genomic Regulation (CRG), The Barcelona Institute of Science and Technology (BIST), Barcelona, 08003, Spain; Department of Medicine and Life Sciences, Universitat Pompeu Fabra (UPF), Barcelona, 08003, Spain; Lymphoid Neoplasms Program, Institut d’Investigacions Biomèdiques August Pi i Sunyer (IDIBAPS), Barcelona, 08036, Spain

**Keywords:** Enhancers, Gene Regulation, DNA methylation, B cells

## Abstract

Three-dimensional genome organization represents an important layer of genome regulation. While topologically associating domains generally avoid promiscuous promoter-enhancer interactions, they also offer opportunities to co-regulate gene expression. This has mainly been explored in the context of shared promoter-enhancer hubs, but whether enhancers can be retargeted in physiological contexts remains underexplored. To shed light on this, we explored whether enhancer retargeting is a common phenomenon along B-cell differentiation. In addition, we explored the potential role of promoter DNA methylation in this context. By integrating multiple datasets, we show that topologically associating domains are regulatory neighbourhoods in which co-occurring expression changes often behave in the same direction, while promoter enhancer retargeting is likely a rare event. Overall, these results provide new observations that are important to better understand co-regulation of gene expression.

## Introduction

The mammalian 3D genome is organized into compartments, topologically associating domains (TADs) and loops that are essential to control gene expression^1^. Disruptions of TAD borders can lead to aberrant gene expression in developmental disorders and cancer^2,3^. Besides restricting promiscuous enhancer usage, TADs also offer the opportunity to co-regulate expression of neighbouring genes; concurrent transcription within TADs has been observed suggesting that a certain level of co-regulation exists^4^. How this is regulated, though, remains incompletely understood. Shared gene regulatory 3D hubs harbouring multiple promoters may contribute, but also alternating single promoter-enhancer contacts followed by prolonged transcriptional bursting may play a role^5-7^. A recent study has provided further insights into co-regulation of gene expression *in cis*, showing that genomic disruption of promoter-specific CTCF sites in cancer can lead to enhancer release and retargeting (ERR) to neighbouring genes^8^. This finding demonstrates that promoters can compete for the same enhancer, which opens the door to speculate that this may also occur in non-pathological conditions, under the control of epigenetic, rather than genetic mechanisms. One such mechanism could be driven by DNA methylation (DNAm) that can inhibit binding of DNAm-sensitive transcription factors, such as CTCF, to DNA^9^.

Here, we explored the occurrence of ERR in the physiological context of B-cell differentiation, with a particular focus on understanding the role of promoter DNAm. Following the original ERR model, we hypothesized that enhancers can be released in association to promoter DNAm gain (gene A) and retargeted to a neighbouring gene (gene B), leading to respective expression decrease of gene A and increase of gene B (scenario 1, Suppl. Fig. 1a). In addition, we investigated the opposite scenario, whereby promoter DNAm loss favours enhancer attraction (gene C), forcing the release from a neighbouring gene (gene D) (scenario 2, Suppl. Fig. 1a). By integrating different available layers of information we show that, even though promoter DNAm is associated with anticorrelated gene expression changes, DNAm-driven ERR is not a widespread phenomenon along B-cell differentiation. While identifying few gene pairs that might be regulated via this process, our results suggest that the genome overall has not been shaped to favour this level of regulation; it rather seems to ensure that gene expression changes of neighbouring genes coincide. In summary, our study sheds new light on co-regulation of gene expression in physiological contexts.

## Results

### Enrichment of coordinated transcriptional changes in TADs along B-cell differentiation

Evidence for potential ERR in physiological context can be obtained by focusing on anticorrelated gene expression within TADs along the course of differentiation, as ERR results in opposite gene expression changes of neighbouring genes. To study this phenomenon, we characterized differentially expressed genes (DEG) along seven consecutive B-cell differentiation stages from hematopoietic stem and progenitor cells (HSPC) to naive B cells (NBCs) (absolute FC > 1.5, FDR < 0.05) using publicly available data^10^ (Fig. 1a). We then assigned all analysed genes to previously defined, B-cell related TAD locations^11^ and classified all 3,261 TADs into one of the following categories for each of the six B-cell stage transitions; absence of gene expression changes (no change); containing a single up- or downregulated gene (single up/down); multiple up- or downregulated genes (multiple up/down); or harbouring genes changing expression in both directions (up and down) (Fig. 1b). The latter pattern may reflect a context in which enhancer activity shifts from one gene to another in line with the ERR model. To determine if TAD categories were enriched compared to expected values, we generated null distributions of their frequencies through random gene subset sampling and calculated the associated random-sampling based TAD category frequencies (Fig. 1c, Suppl. Table 1). This allowed us to conclude that “multiple up” and “multiple down” TADs were significantly more frequent than expected across basically all transitions, which aligns with previous observations that multiple genes in the same TAD often behave in the same direction^4^. In contrast, “up and down” TADs, where ERR target gene pairs may reside, were less frequent than expected across all differentiation transitions, with significant depletion in five out of six. This TAD category, although observed, thus occurs less frequently than expected by chance. Of note, gradually lowering the gene expression FC threshold yielded similar results; even when considering very subtle gene expression changes, “up and down” TADs remained depleted (Suppl. Table 1). Since the presence of oppositely behaving neighbouring genes is a key feature of ERR, our findings suggest that ERR is not a widespread phenomenon during B-cell differentiation. In summary, the human genome may overall not be organized to favour enhancer retargeting, but rather to facilitate concurrent expression of neighbouring genes.

**Figure 1.**
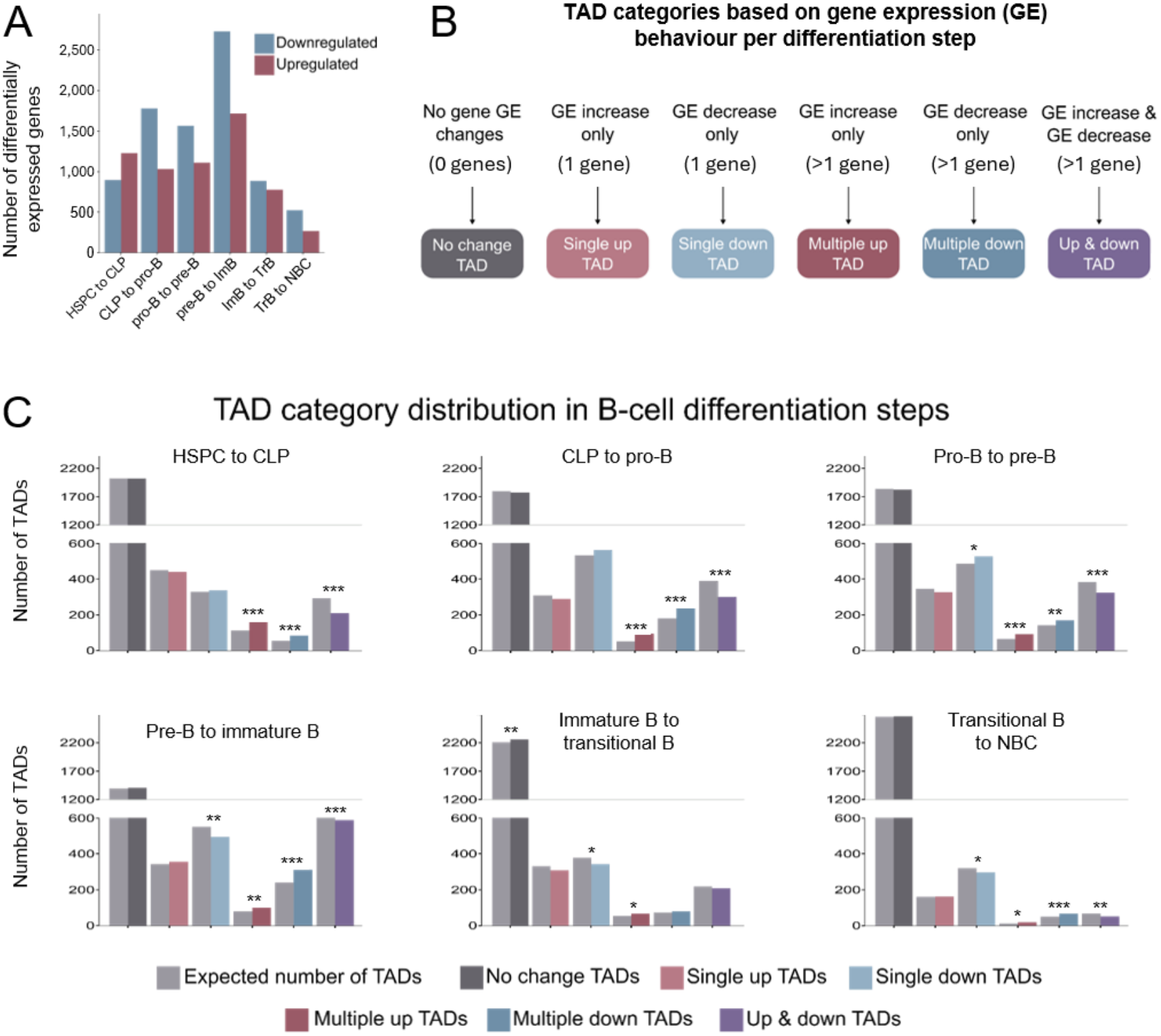
Gene expression behaviour along B-cell differentiation. A) Number of differentially expressed genes in six B-cell stage transitions. B) TAD categorisation based on differential gene expression events. C) TAD category distributions in six B-cell stage transitions. Expected TAD category distributions were assigned via 1,000 permutations. Significance was assessed by permutation tests. HSPC, hematopoietic stem and progenitor cell; CLP, common lymphoid progenitor; ImB, immature B cell; TrB, transitional B cell, NBC, naive B cell. Significance: *p ≤ 0.05, **p ≤ 0.01, ***p ≤ 0.001.

### Rare DNA methylation-driven enhancer release and retargeting in B cells

To assess whether ERR may occur in the context of DNAm changes, we next integrated gene expression dynamics with genome-wide promoter DNAm changes using publicly available data^12^. Of note, whereas gene expression changes could be assessed across several consecutive B-cell differentiation stages, the available whole-genome bisulfite sequencing (WGBS) data covered only two broad B-cell transitions: from HSPCs to pre-B cells, and from pre-B cells to NBCs, referred to as B-cell commitment and maturation respectively. As reported, we observed that most dynamic CpGs (79.0%-95.9%) showed loss of DNAm during these transitions, while only a small fraction (4.9%-12.7%) was linked to promoters (Suppl. Table 2). Nevertheless, a significantly higher fraction of genes that altered promoter DNAm showed anticorrelated gene expression changes compared to the remaining genes, especially during B-cell commitment (Fig. 2a). Important to note is that many DEGs were not associated with promoter DNAm changes, indicating that this layer alone is not sufficient to explain gene expression changes. To obtain further insights in this observation we investigated transcription factors binding sites (TFBS) for CpGs in promoters linked to differential expression; specifically comparing those showing anticorrelation between DNAm and expression changes with the ones that did not display this pattern (Suppl. Table 3). We identified a clear potential role for developmental SOX and NKX family members^13,14^ in associating DNAm gain to gene expression loss in B-cell commitment and B-cell maturation, respectively. In the opposite direction we identified potential links with B-cell regulating EBF and AP-2 family members^15,16^. Intriguingly, during B-cell commitment, binding sites for these TFs were equally present in promoters that lost DNAm without associated gene expression changes, suggesting that TF binding and DNAm loss anticipate transcriptional effect, in line with a potential role as pioneer TFs.

**Figure 2.**
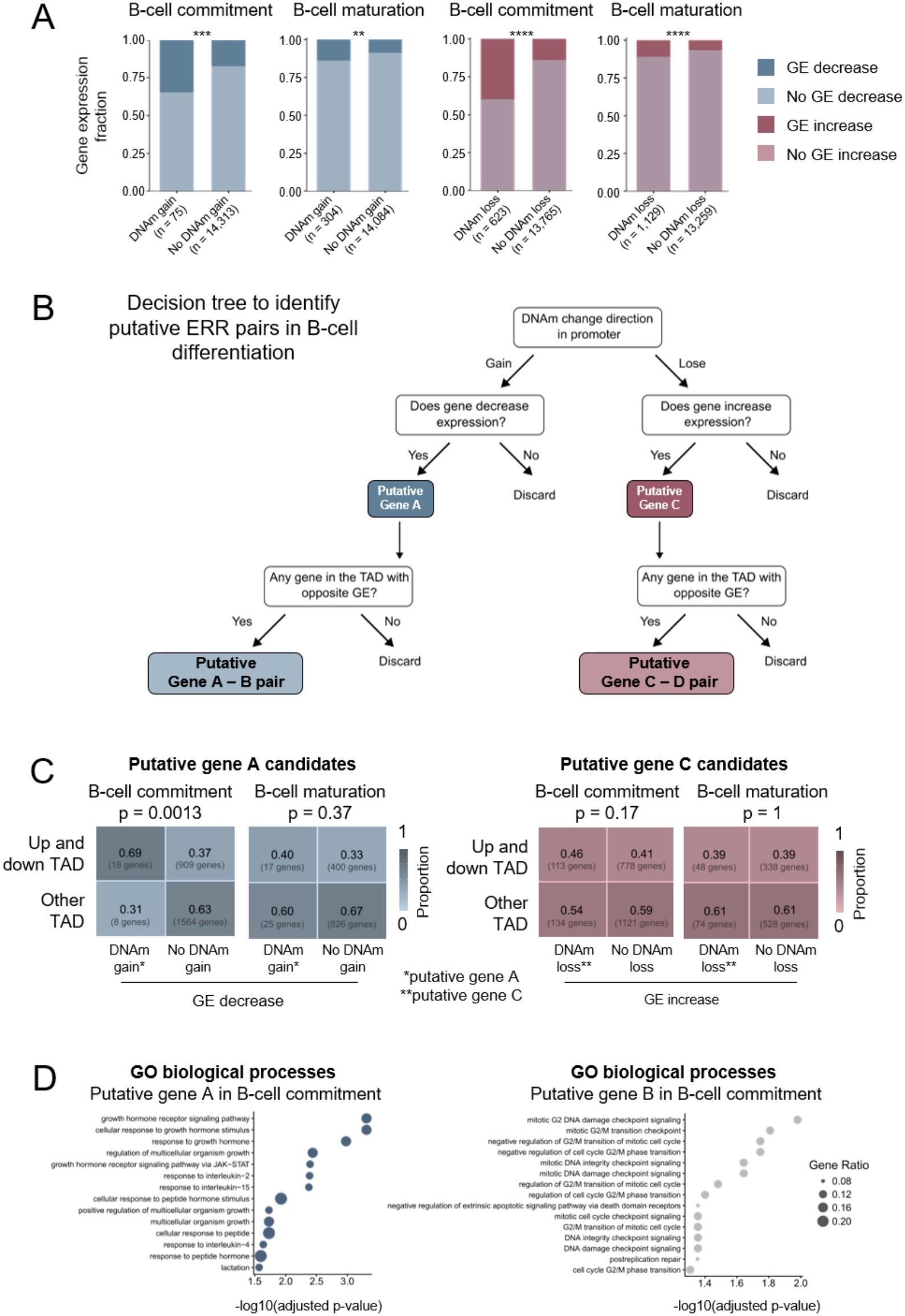
Putative DNAm-driven ERR effects. A) Fraction of genes with or without promoter DNAm gain in relation to gene expression decrease (left) or with or without promoter DNAm loss in relation to gene expression increase (right). Each gene is counted once and is considered to gain or lose DNAm if at least one CpG in its promoter displays this behaviour. B) Decision tree to identify putative DNAm-driven ERR gene pairs, following hypothetical scenario 1 (left) or scenario 2 (right) from supplementary figure 1. C) Classification of genes according to promoter DNAm changes and location in “up & down” TADs. The left upper corner in each table corresponds to the putative DNAm-driven ERR scenario, according to hypothetical scenario 1 (left) or scenario 2 (right) from supplementary figure 1. Significance was assessed using a chi-square test. D) Gene ontology enrichment of biological processes of putative gene A (n=18, left) and gene B (n=28, right) candidates during B-cell commitment, compared against all protein-coding genes in the genome. For both, only significant terms regarding adjusted p-values were shown. GE, gene expression. Significance: **p ≤ 0.01, ***p ≤ 0.001, ****p ≤ 0.0001. ERR = enhancer release and retargeting.

To examine the DNA-driven ERR hypothesis, we further investigated the TADs that contain both up- and downregulated genes as well as promoter DNAm changes that anticorrelated with gene expression. We defined putative DNAm-driven ERR gene pairs inside these TADs, comprising a gene showing anticorrelated promoter DNAm and expression change (referred to as gene A/C) and its neighbouring genes displaying opposing differential expression effects (referred to as gene B/D) (Fig. 2b, Suppl. Fig. 1). Based on these criteria, we identified 131 candidate pairs for B-cell commitment (18 gene A-B, and 113 gene C-D pairs) and 65 candidate pairs for B-cell maturation (17 gene A-B, and 48 gene C-D pairs) (Fig. 2c). To evaluate the role of DNAm we compared the frequency of putative gene A/C candidates in up and down TADs with the frequency observed for genes showing the same DEG but no promoter DNAm effects. A significant enrichment was only observed for the 18 gene A candidates in B-cell commitment (69% vs. 37%, 1.86 fold enrichment, p-value 0.013) (Fig. 2c). This suggests that if promoter DNAm plays a direct role in ERR, it is most likely at these gene A-B pairs in the earliest stage of B-cell differentiation, while for the other three subsets of candidate pairs this is unlikely. Our 18 gene A candidates (that decrease expression) were mainly related to signalling, while the associated 28 gene B candidates (that increase expression) were almost exclusively related to mitosis (Fig. 2d, Suppl. Table 4). As downregulation of signalling pathways and upregulation of proliferation-related genes are well-described features of early B-cell differentiation^17^, it is difficult to disentangle whether our findings reflect a specific biological relationship or simply a broader transcriptional effect accompanying differentiation. At the gene regulatory level, only binding sites of PRDM5 were significantly associated to promoter DNAm changes in our 18 gene A candidates, when compared to all other CpGs in promoters that gained DNAm but did not relate to ERR (Suppl. Table 3). This finding suggests a possible indirect connection between DNAm-driven ERR and the regulatory factor PRDM5 that is known to interact with CTCF and cohesin^18^. It remains difficult, though, to envision how DNAm-driven ERR could be mediated via TF binding, as only three of our gene A promoters overlapped with chromatin accessibility peaks indicative for TF binding^10^ (Suppl. Table 4). In summary, while DNAm-driven ERR may occur during early B-cell differentiation, it likely affects only a few genes, and the mechanism of action remains to be elucidated.

## Discussion

Even though ERR has been shown to occur in cancer, our analyses suggest that it is not a widespread phenomenon along B-cell differentiation. While further studies need to determine whether our results represent a paradigm for normal differentiation, they point into the direction that ERR may be a specific consequence of genetic disruption in cancer, without existence of a common epigenetically regulated counterpart in healthy cells. In other words, under physiological conditions, enhancers seem to be able to regulate several promoters without clear evidence for promoter competition. Direct evidence for this has been provided by a recent study, showing that deletion or repression of an enhancer regulating two distal, functionally distinct genes within the same TAD reduced expression of both genes, while silencing either promoter did not affect expression of the other, distant gene^19^. While rare, our analysis allows us to consider that some gene pairs are regulated through DNAm-driven ERR during early B-cell differentiation. This matches with the fact that the association between promoter DNAm and gene expression is particularly observed in early B-cell differentiation; more than 30% of promoter DNAm changes are anticorrelated with gene expression at this stage, while this drops to less than 15% in later differentiation stages. This may be due to a more accurate DNAm maintenance during early differentiation, while at later stages epigenetic drift may come more into play^20^. Importantly, further functional studies including epigenome editing are required to validate the occurrence of DNAm-driven ERR in the few, identified gene pairs. In the broader sense though, our results support a model in which concurrent gene expression within TADs may occur through shared regulatory promoter-enhancer hubs, shared enhancers or shared transcriptional environments. Overall, this shows that TADs provide regulatory neighbourhoods in which coordinated expression can occur, without overt promoter competition but rather concurrent transcriptional control.

### Limitations

One of the main limitations of our study is that whole-genome DNAm data was only available for HSPCs, pre-B cells, and NBCs, with more limited array-based information for pro-B cell and immature B cells. To match the datasets, we refined the associated gene expression to the differentiation intervals in which DNAm changes are most prominent. However, incomplete stage matching may have led to some false-positive and false-negative DNAm-driven ERR candidates. Another important limitation relates to the origin of the DNAm dataset. DNAm data from HSPCs and pre-B cells relate to fetuses, whereas the NBC data was obtained from adults. In contrast, the entire gene expression dataset was derived from adult cells. Therefore, some of the observed changes may reflect differences between fetal and adult methylomes rather than differentiation-related differences.

## Acknowledgements and funding

We acknowledge support of the Spanish Ministry of Science and Innovation through the Centro de Excelencia Severo Ochoa (CEX2020-001049-S funded by MCIN/AEI/10.13039/501100011033), the Generalitat de Catalunya through the CERCA programme, and the EMBL partnership. This work was supported by the Spanish Ministry of Science and Innovation (PID2021-123635NB-I00 to RB funded by MCIN/AEI/10.13039/501100011033/FEDER, UE), The Spanish Ministry of Science, Innovation and Universities (PID2025-169889NB-I00 to RB funded by MCIU/AEI/10.13039/501100011033/ FEDER, UE). The publication is part of the PRE2022-101739 fellowship funded by MICIU/AEI/10.13039/501100011033 and by FSE+ to RGA. LA was supported by a fellowship from the EMERALD project funded by the European Union’s Horizon 2020 research and innovation programme under the Marie Sklodowska-Curie grant agreement No 101034290 and financed by MCIN/AEI/10.13039/501100011033. AS was supported by the FI-STEP predoctoral fellowship (grant reference 00211) of the Department of Research and Universities of the Generalitat de Catalunya, co-funded by the European Social Fund Plus. These results reflect only the author’s view, and the funders are not responsible for any use that may be made of the information it contains.

## Author contributions

Conceptualisation: RB with input from RGA; Data analysis: RGA, JD, HT, LA, AS and RB; Manuscript writing – first draft: RGA, RB and LA; Manuscript writing – review and editing: RGA, JD, HT, LA, AS and RB; Supervision: RB; Funding acquisition: RB, RGA, LA and AS.

## Data availability

No new data was generated in this study. All used data was mined from previous studies and can be found under the accession numbers EGAD00001002434, EGAD00001002330, EGAD00001002291, and EGAD00001002361, or at https://translationalbio.shinyapps.io/brex/.

## Materials and Methods

### 1. Differential gene expression analysis

Gene expression data across B-cell differentiation, comprising fold change and FDR values, were mined from Planell et al^10^. Genes were filtered based on the presence of a HGNC and a ENSEMBL stable IDs. ENSEMBL gene IDs were then used in BioMart^21^ to obtain 72,512 transcripts corresponding to 14,388 unique protein-coding genes. All downstream analyses were performed using these genes. Differentially expressed genes (DEGs) were identified across six consecutive B-cell differentiation steps: HSPC to CLP, CLP to pro-B cell, pro-B to pre-B cell, pre-B to immature B cell, immature B to transitional B cell, and transitional B cell to NBC. For each differentiation step, genes were classified as significantly upregulated or downregulated using an FDR < 0.05 and an absolute fold change > 1.5.

### 2. Differential DNA methylation analysis

We used whole-genome bisulfite sequencing (WGBS) and Infinium HumanMethylation450 BeadChip array data (Illumina) from Kulis et al^12^. WGBS data were used to assess DNAm changes from HSPC to pre-B cell and from pre-B cell to NBC. The 450K array data provided additional intermediate B-cell populations, including pro-B and immature B cells, and were used to assess DNAm dynamics across these intermediate differentiation stages. The array dataset comprised 470,414 CpGs and included six hematopoietic progenitor samples, six pro-B cell samples, six pre-B cell samples, four immature B cell samples and ten blood-derived NBC samples. Mean DNAm values were calculated for each CpG within each B-cell population across replicates. Dynamic CpGs were assigned for the HSPC to pre-B cell and pre-B cell to NBC stage as follows: (i) difference among replicates of the same differentiation stage < 0.25, and (ii) consecutive differentiation stages go from low (mean beta-value <0.3) to high (mean beta-value >0.7) or vice versa. In case a CpG appeared in the WGBS and the array data set, the array-based assignment was used as this dataset had more replicates.

### 3. Topologically associating domain analysis

TAD information splitting the genome in 3,261 TADs was mined from Beekman et al^11^ and 14,297/14,388 protein-coding genes could be assigned to a TAD (few genomic regions and their associated genes could not be assigned to a TAD during the lift over process), resulting in 14,506 gene-TAD combinations (some genes overlapped more than one TAD). For each differentiation step, TADs were classified into six categories according to the expression changes of the genes they contained: no significantly changed genes, a single upregulated gene, a single downregulated gene, multiple upregulated genes, multiple downregulated genes, or both upregulated and downregulated genes. To assess whether observed TAD category frequencies differed from those expected by chance, two random, non-overlapping sets of genes were sampled from the 14,297 unique genes; representing randomly chosen upregulated and downregulated genes, preserving the observed numbers of these gene subsets for each differentiation step. The sampled genes were subsequently assigned to their corresponding TADs and TADs were assigned to one of the six categories. This procedure was repeated 1,000 times, and the observed number of TADs in each category was compared with the corresponding distribution generated by the randomizations. To that end, a simulation was scored as 1 if the simulated value was equal or greater (for enrichments) / equal or smaller (for depletions) than the observed value; otherwise, it was scored as 0. Next, a one was added to the sum of the scores followed by dividing by 1,001, following a common practice in permutation testing to add the actual sample as one of the permutations.

### 4. Integration of promoter DNAm and gene expression

Promoter regions were defined as being located 1.5 kb upstream and downstream of each transcription start site (TSS) using the BioMart annotations generated for the 72,512 transcripts belonging to the 14,388 protein-coding genes described above. Dynamic CpGs defined above were overlapped with these promoter regions and assigned to the corresponding genes. For each gene, DNAm gain or loss at their promoters (within 1,500 bp of the TSS) was assigned when at least one overlapping dynamic CpG changed in the corresponding direction. To assess the association between promoter DNAm and gene expression changes, genes were classified according to the presence or absence of the corresponding DNAm and gene expression change; particularly linking promoter DNAm gain to decreased expression and promoter DNAm loss to increased expression. To align the broad DNAm changes (that were mainly based on WGBS data) with the finer gene expression transitions in the best possible way, we used available 450K array data that covers more B-cell differentiation stages, allowing to infer when the majority of DNAm changes occur. During B-cell commitment, most changes (70.5% of DNAm loss and 100% of DNAm gain) occur early from HSPC to pro-B cells, while almost all changes along B-cell maturation (97.8% of DNAm loss and 100% of DNAm gain) occur late from immature B cells to naive B cells. Therefore, we used gene expression data from HSPCs to pro-B cells for B-cell commitment and from immature B cells to naive B cells for B-cell maturation to link with DNAm changes. For each comparison, a 2 x 2 table of gene counts was generated using the 14,388 protein-coding genes included in the analysis. Chi-square tests were used to assess whether promoter DNAm changes were significantly associated with gene expression changes in the opposite direction.

### 5. Identification of DNAm-driven ERR candidate pairs

To identify potential DNAm-driven ERR candidates, genes showing the expected inverse relationship between promoter DNAm and gene expression were integrated with the TAD categories. For scenario 1, gene A candidates were defined as genes showing promoter DNAm gain and decreased gene expression located in “up & down” TADs. For scenario 2, gene C candidates were defined as genes showing promoter DNAm loss and increased gene expression located in an “up & down” TADs. Genes within the same TAD that changed expression in the opposite direction to gene A/C in the same differentiation stage were considered gene B/D candidates. To assess whether genes with anticorrelated promoter DNAm and gene expression changes were more likely to occur in “up & down” TADs, chi-square tests were performed. For scenario 1, downregulated genes with promoter DNAm gain were compared with downregulated genes without promoter DNAm gain. For scenario 2, upregulated genes with promoter DNAm loss were compared with upregulated genes without promoter DNAm loss.

### 6. Gene Ontology analysis

Enrichment analysis was performed using the 165 clusterProfiler R package (v4.10.1)^22^. Ensembl gene IDs and gene symbols were mapped to Entrez IDs using the org.Hs.eg.db Homo sapiens annotation database. GO Biological Process (BP) enrichment was assessed using enrichGO, with Benjamini-Hochberg (BH) correction for multiple testing. A p-value cutoff of 0.05 and a q-value cutoff of 0.1 were used.

### 7. Transcription factor binding site analyses

For each selected CpG set and its corresponding background CpG set, sequences extending 50 bp upstream and downstream of the CpG were extracted from the hg38 human reference genome using BSgenome.Hsapiens.UCSC.hg38 and the getSeq function from the Biostrings R package (v2.78.0). TF motifs were defined via SEA using default settings as described^23^. A non-redundant set of TF motifs from the 2024 JASPAR CORE vertebrate collection was used^24^. Motif enrichment was assessed using a one-tailed Fisher’s exact test. For comparisons where the background sets were too large, a random subset was chosen comprising two times the number of test sequences. Median values of true and false positive rates and adjusted p-values were calculated over 1,000 iterations of these random background subsets.

