## Supplementary Figure 1 and Table Legends for "Coordinated expression of neighbouring genes is favoured over enhancer retargeting during B-cell differentiation"

#### Contents



**Supplementary Table Legends**..........Page2

**Supplementary Figure 1**..........Page3

### Supplementary Table Legends

**Supplementary Table 1. TAD category frequencies.** Observed and expected TAD category frequencies along B-cell differentiation, including p-values for enrichment and depletion of observed compared to expected frequencies. HSPC, hematopoietic stem and progenitor cell; CLP, common lymphoid progenitor; NBC, naive B cell; TAD, topologically associating domain.

**Supplementary Table 2. Number of dynamic CpGs.** Number of CpGs that gain or lose DNAm during B-cell commitment (from HSPCs to pre-B cells) or B-cell maturation (from pre-B cells to NBCs) at genome-wide level or in promoters (within a window of 1,500 bp around the transcriptional start site).

**Supplementary Table 3. Transcription factor binding site results.** Transcription factor binding site output for promoter CpGs gaining or losing DNAm in association to anticorrelated gene expression, compared to CpGs showing only the corresponding gene expression (left) or promoter DNAm (right) change. In the last sheet, the CpGs in promoters of gene A candidates (n=17) are compared with all other promoter CpGs gaining DNAm (n=70). If median values are given, a random background was chosen (2x the number of CpGs of the test dataset), which was repeated along 1,000 iterations. TP = true positive; FP = false positive; nr.sign = number of significant iterations with padj $< 0.05$; padj = adjusted p-value; difference = TP percentage minus FP percentage; pos = number of CpGs in the test set, neg = number of CpGs in the background set; maturation/commitment = B-cell maturation/B-cell commitment.

**Supplementary Table 4. DNAm-driven ERR gene candidates.** Gene A and their corresponding gene B candidates from HSPC to pro-B cells. Gene A candidates show promoter DNAm gain and gene expression decrease, whereas gene B candidates within the same TAD show a gene expression increase. HSPC, hematopoietic stem and progenitor cell; CLP, common lymphoid progenitor; TAD, topologically associating domain.

### Supplementary Figures

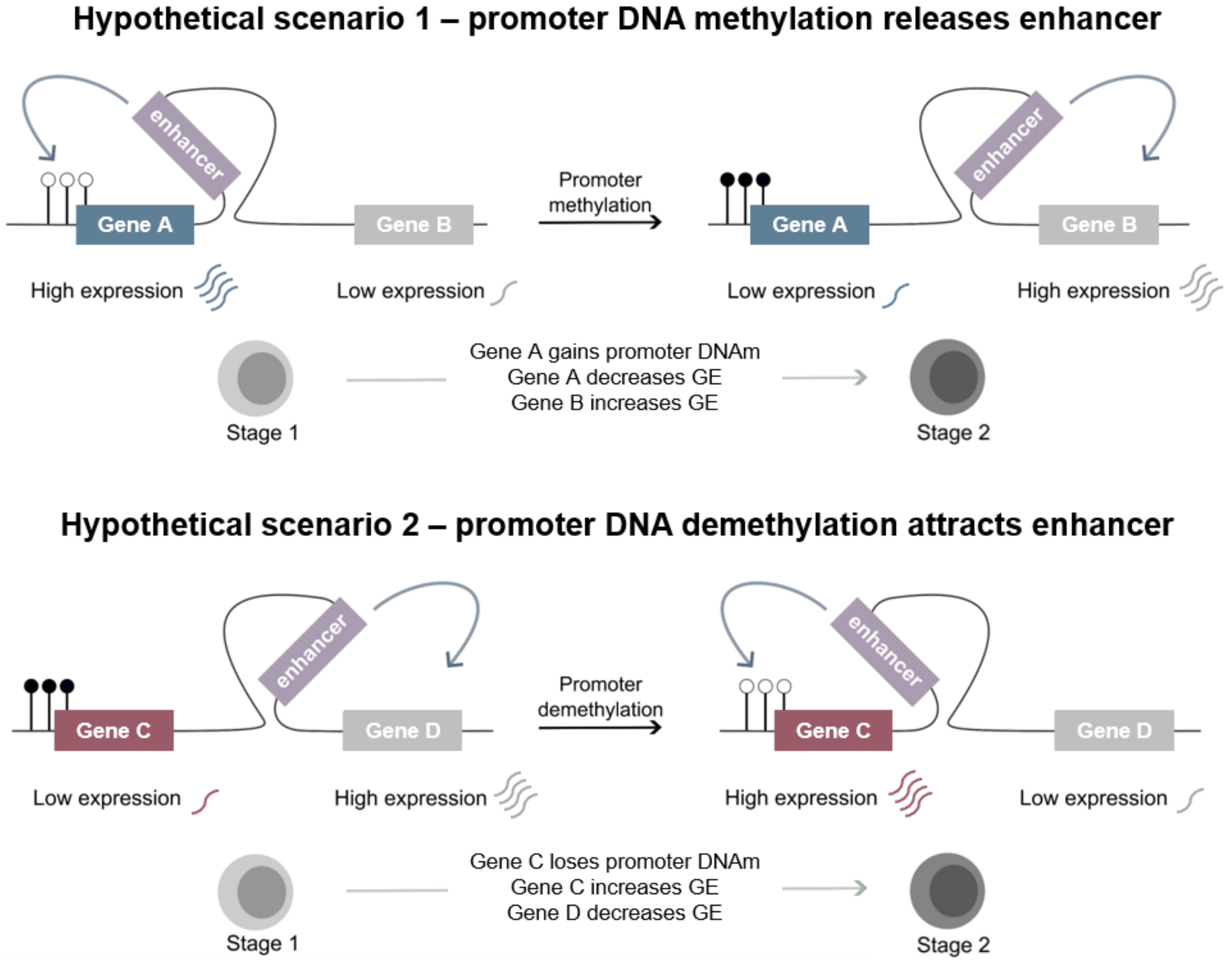


**Supplementary Figure 1. Hypothesis.** Graphical representation of hypothetical scenarios of DNAm-driven enhancer release and retargeting (ERR). Scenario 1 (upper panel): gain of promoter DNA methylation at gene A, resulting in release of the enhancer to gene B, together with reduced expression of gene A and increased expression of gene B. Scenario 2 (lower panel): loss of promoter DNA methylation at gene C, resulting in attraction of the enhancer from gene D to gene C, together with increased expression of gene C and reduced expression of gene D.
